# Exogenous attention modulates vergence eye movements without orienting in depth

**DOI:** 10.64898/2026.12.18.773851

**Authors:** Dilara Erişen, Guillaume S. Masson, Frank Bremmer, Martin Szinte, Baptiste Caziot

## Abstract

Visual attention and eye movements are tightly coupled, yet little is known about how attention is deployed across depth in three-dimensional (3D) visual environments. Here, we investigated whether spatial attention and vergence eye movements are modulated by binocular disparity in a 3D cueing paradigm. Participants performed a motion discrimination task while we manipulated the binocular disparity of a cue, target, and distractor independently. Despite robust spatial cueing effects in two dimensions, with higher sensitivity and faster responses when the cue coincided with the target location, we found no evidence that task performance was modulated by the relative depth between the cue and the target. However, the appearance of the stimuli elicited clear and systematic vergence eye movements driven by the disparities of both the cued and uncued stimuli. Critically, vergence responses were stronger for cued than uncued stimuli, and this difference correlated positively with the magnitude of cueing effect on task performance across participants. These results demonstrate that while attentional selection in depth is not reflected in discrimination performance, disparity signals were nonetheless sharpened by the orienting of attention, in a similar manner as the motion signals for discrimination performance. Our results suggest that attention does not operate in a proper, unified, 3-dimensional space but rather on a 2-dimensional representation supplemented by depth information.

## Introduction

Attention allows the visual system to efficiently handle the vast amount of information available in the environment. The visual system cannot process all incoming information simultaneously due to its limited resources. Instead, visual attention selectively allocates the processing resources to relevant information in the environment^1^. This selection can be accompanied by saccadic eye movements, called overt attention, or occur in the absence of saccadic eye movements, called covert attention. The relationship between saccade programming and attention has been extensively investigated and debated^2–5^. An influential theory has been the premotor theory of attention which proposes that activation of the oculomotor system is necessary for visual attention^6^. Under this view, covert attention is simply a saccade that has been programmed but not executed. Conversely, it has been suggested that an attentional shift to the saccade target is required for saccade programming^7,8^. Either way, both accounts propose a strong link between the oculomotor system and visual attention.

Most of the studies on visual attention have used two-dimensional (2D) displays, ignoring the three-dimensional (3D) layout of the visual environment, where information is distributed across different depth planes. A common approach to investigate the allocation of attention across 3D space is to use a spatial cueing paradigm^9^ where the cue carries depth information. While some studies report minimal to no effect of depth-based cueing^10,11^, others found decreased response time^12^ or improved performance^13^ when the target appeared in the same depth plane as the cue compared to when they appeared in different depth planes. In order to fixate objects at different depth planes, the eyes move in opposite directions, carrying out a disjunctive eye movement, called vergence. Vergence occurs in response to binocular disparity in retinal images and serves as an oculomotor cue in depth perception. To our knowledge, only one study has specifically investigated the relationship between vergence eye movements and attention, reporting a modulation of vergence angle by attention^14^. However, this study did not address orienting of attention across depth as it was conducted using a 2D display without depth information.

Here, we investigated vergence eye movements together with task performance in a 3D spatial cueing paradigm where binocular disparity of the cue, the target, and the distractor was manipulated independently. We found a robust spatial cueing effect, with better and faster performance when the cue and target appeared at the same 2D location. However, the cueing effect on task performance was not modulated by binocular disparity. Remarkably, vergence responses were stronger for stimuli at the cued than the uncued location, demonstrating that attention modulates vergence even in the absence of perceptual evidence for attentional selection in depth.

## Results

Participants performed a two-alternative forced-choice (2AFC) motion discrimination task. On each trial, two random dot kinematograms (RDKs) were presented simultaneously: one served as the target and the other served as the distractor. In the target RDK, a fraction of dots moved together in coherent motion, whereas the distractor RDK contained only randomly moving dots. Participants were instructed to report the direction of coherent motion within the target RDK. A brief cue (50 ms) was presented 150 ms prior to stimulus onset, either on the same location as the upcoming target (2D-congruent) or on the opposite location where the distractor was presented (2D-incongruent). The cue was equally likely to appear at the target or the distractor location and was therefore uninformative. After the target and distractor were displayed for 100 ms, two mask RDKs were presented at both locations for 100 ms. Stimuli were presented with five independently manipulated binocular disparity levels (−1, −0.5, 0, 0.5 or 1 degree-of-visual-angle, dva) applied to the cue, target, and distractor. Stimulus configuration and trial sequence are illustrated in Figure 1.

**Fig 1.**
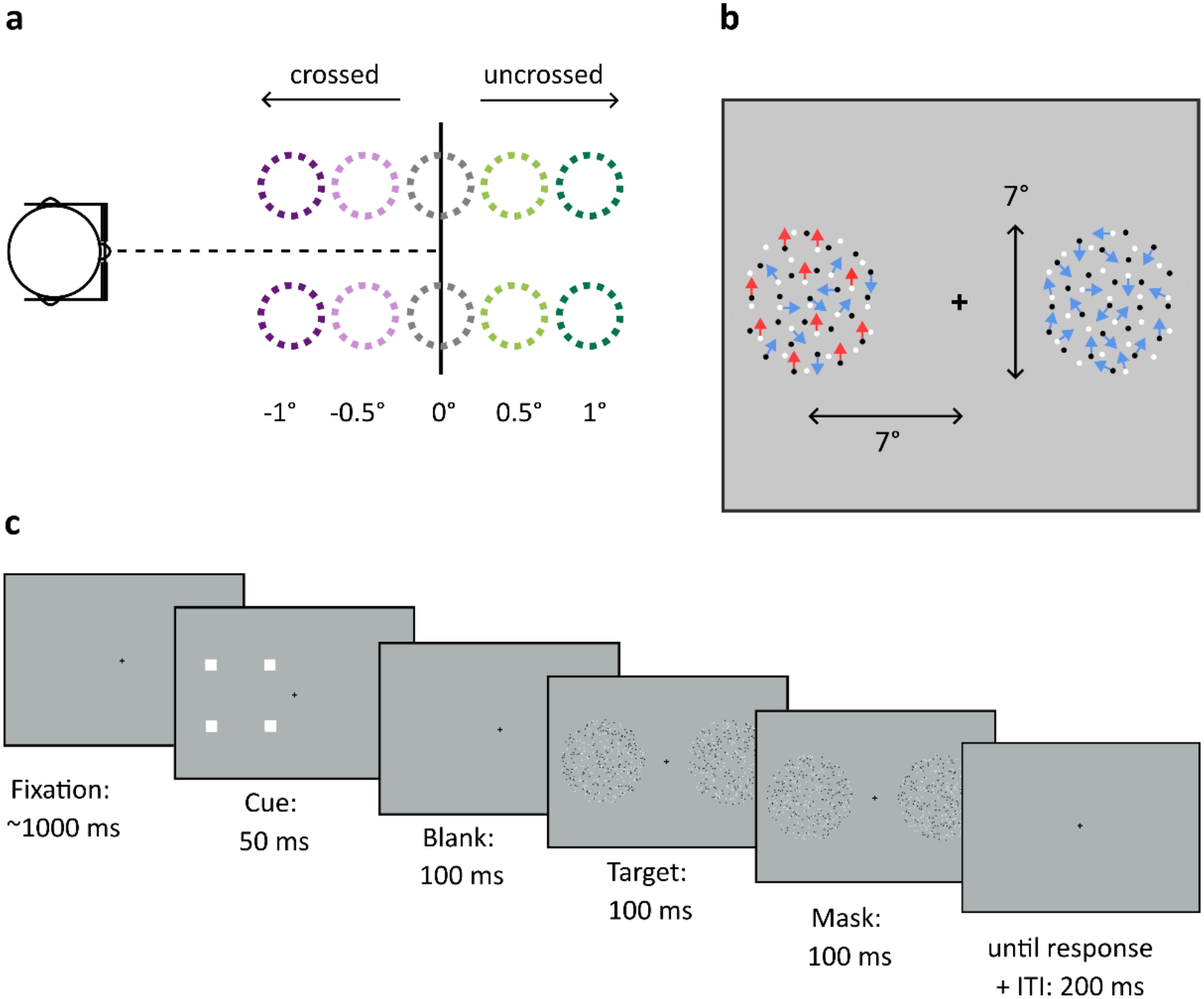
Experimental setup and trial sequence. (a) Three-dimensional display generated using shutter glasses and horizontal disparities of −1, −0.5, 0, 0.5, and 1 dva, producing five perceived depth planes. (b) Two random dot kinematograms (RDKs) were displayed to the left and right of fixation. Within the target RDK, a subset of dots moved coherently upward or downward, and participants reported motion direction. The distractor RDK contained only randomly moving dots. (c) Each trial started with a randomized fixation period of approximately 1000 ms. A brief cue (50 ms) preceded stimulus onset and was presented either at the same visual field as the target (2D Congruent) or at the opposite field (2D Incongruent). Cue-Target Onset Asynchrony (CTOA) was 150 ms. Target and distractor were displayed for 100 ms, followed by a 100 ms mask containing only random motion. Binocular disparities were manipulated independently across stimulus components.

### Attention and task performance

To evaluate the effect of cueing on task performance, we analyzed motion discrimination sensitivity and response times as a function of 2D-congruency, target disparity, and cue disparity. Motion discrimination sensitivity was quantified as d′. Mean d′ across participants as a function of target disparity for each cue disparity level is shown in Figure 2a for 2D-congruent and in Figure 2b for 2D-incongruent trials. Figure 2d and 2e show median response times averaged across participants in the same format. Visual inspection of the data suggests a clear benefit of 2D-congruency, with higher sensitivity (i.e. ∼2x increase in d’) and faster responses (∼10% decrease in reaction time) on 2D-congruent compared to 2D-incongruent trials. However, sensitivity and reaction time remained flat across target disparities, showing no systematic modulation by either target or cue disparity.

**Fig. 2.**
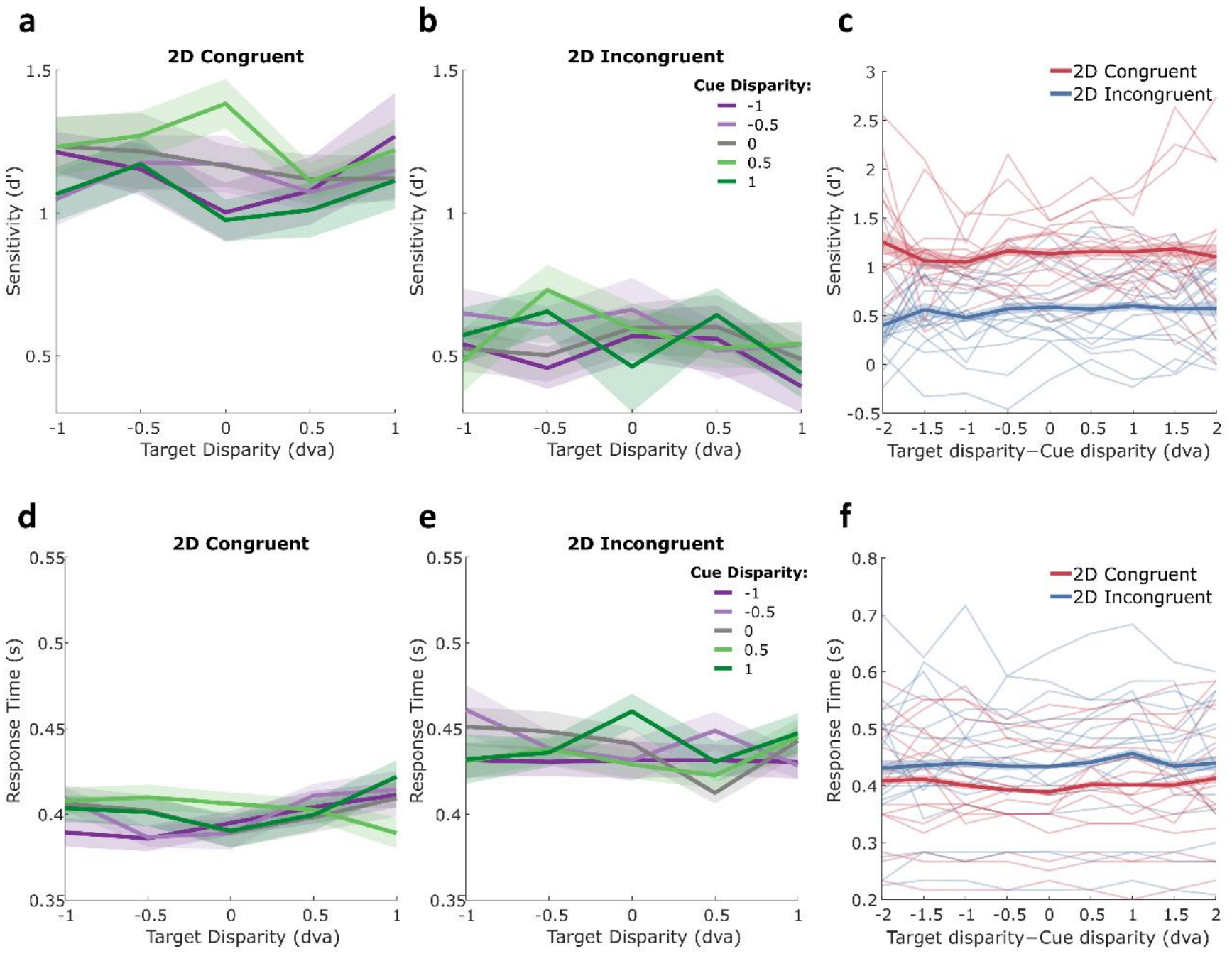
Motion discrimination sensitivity and response times across disparity conditions. (a) Motion discrimination sensitivity (d′) averaged across participants as a function of target disparity for 2D-congruent condition. Separate lines indicate cue disparity. (b) Same as (a) for 2D-incongruent condition. (c) d′ averaged across participants as a function of disparity difference (target disparity−cue disparity) for 2D-congruent and 2D-incongruent conditions. Thin lines show d′ values of individual participants. Note that the y-axis differs from (a) and (b) to accommodate the full range of individual participant data. (d) Median Response Time (RT) averaged across participants as a function of target disparity for 2D-congruent condition. Separate lines indicate cue disparity. (e) Same as (d) for 2D-incongruent condition. (f) Median RT averaged across participants as a function of disparity difference (target disparity−cue disparity) for 2D-congruent and 2D-incongruent conditions. Thin lines show individual d′ values. Note that the y-axis differs from (d) and (e) to accommodate the full range of individual participant data. Shaded areas represent within-participant standard error corrected according to the Cousineau-Morey method.

To quantify these effects, we used a linear mixed-effects model with 2D-congruency, target disparity, and cue disparity as fixed effects and participant as a random effect. For motion discrimination sensitivity, there was a significant main effect of 2D-congruency, with higher sensitivity in 2D-congruent compared to 2D-incongruent conditions (F(1,842)=377.36, *p*<0.001). There were no significant main effects of target disparity (F(1,842) = 1.20, *p* = 0.27) or cue disparity (F(1,842) = 0.28, *p* = 0.60) and none of the interactions between 2D-congruency and disparity effects were significant (all *ps* > 0.60). A similar pattern was observed for response times, with faster responses in 2D-congruent compared to 2D-incongruent conditions (F(1,842) = 156.33, *p* < 0.001). No significant main effects of target disparity (F(1,842) = 0.95, *p* = 0.33) or cue disparity (F(1,842) = 0.65, *p* = 0.42) were observed, and none of the interactions between 2D-congruency and disparity effects reached significance (all *ps* > 0.08).

One possible explanation for the absence of disparity-dependent effects is that the binocular disparities experienced by participants may have differed from the expected disparities because of the variability in fixation disparity at the time of stimulus onset, due to both the participants’ variability and to the small but systematic changes in vergence eye-posture elicited by the appearance of the cue that we document in the next section. To test this possibility, we corrected the displayed disparity values both for the cue and the target on a trial-by-trial basis by subtracting the vergence angle measured at cue and target onset and calculated the disparity difference (target − cue) from these corrected values. The resulting disparity differences were binned into 0.5 dva intervals and used to recompute motion discrimination sensitivity and response times as a function of corrected disparity difference.

Figure 2c shows the across-participant means of d′ as a function of the disparity difference. Sensitivity was consistently higher in 2D-congruent compared to 2D-incongruent conditions across disparity differences, consistent with the well-established spatial cueing effect in 2D. However, the disparity difference did not appear to have an effect on sensitivity. Motion discrimination sensitivity was analyzed using a linear mixed-effects model with 2D-congruency and disparity difference as fixed effects and participant as a random intercept. We observed a significant main effect of 2D-congruency, with improved performance in 2D-congruent compared to 2D-incongruent conditions (F(1,302) = 269.81, *p* < 0.001). There was no significant main effect of the disparity difference (F(1,302) = 0.78, *p* = 0.38) and the interaction between 2D-congruency and disparity difference was not significant (F(1,302) = 0.14, *p* = 0.71).

Figure 2f shows the across-participant means of median response time as a function of the disparity difference. Response times were faster in 2D-congruent compared to 2D-incongruent conditions, confirming the difference in discrimination performance, while disparity difference appeared to have no effect on response time. An analogous linear mixed-effects model was fitted to the median response times using the same fixed effects and random intercept structure. The analysis revealed a significant main effect of 2D-congruency, with faster responses in congruent compared to incongruent conditions (F(1,302) = 117.39, *p* < 0.001). There was no significant main effect of disparity difference (F(1,302) = 1.46, *p* = 0.23), and the interaction between 2D-congruency and disparity difference was not significant either (F(1,302) = 0.74, *p* = 0.39).

Together, these results demonstrate a robust effect of 2D-congruency on both motion discrimination sensitivity and response times, indicating that attentional capture by the cue was successful, even though it was uninformative. However, despite this reliable spatial cueing effect, we found no evidence that task performance was modulated by binocular disparity.

### Attention and vergence eye movements

Building on the effect of cue location on task performance, which showed reliable attentional allocation to the cued location in 2D, we next asked whether this attentional deployment was also reflected in short-latency vergence eye movements. We evaluated vergence responses based on cued and uncued 2D location independently of 2D-congruency. Figure 3 shows vergence angle as a function of time relative to target onset for different disparity levels shown in the cued location (3a), averaged over disparities at the uncued location; and as a function of different disparity levels at the uncued location (3b), averaged over disparities at the cued location. In both cases, the participants’ vergence angles clearly started to deviate from fixation at about 130 ms after stimulus onset. Crossed disparities (negative) elicited clear convergence eye movements, while uncrossed disparities (positive) elicited divergence eye movements. Importantly, the disparity at the cued location produced a stronger modulation of the vergence response than the disparity presented at the uncued location. This effect was evident even when 2D-congruency was taken into account (see Figure S1).

**Fig. 3.**
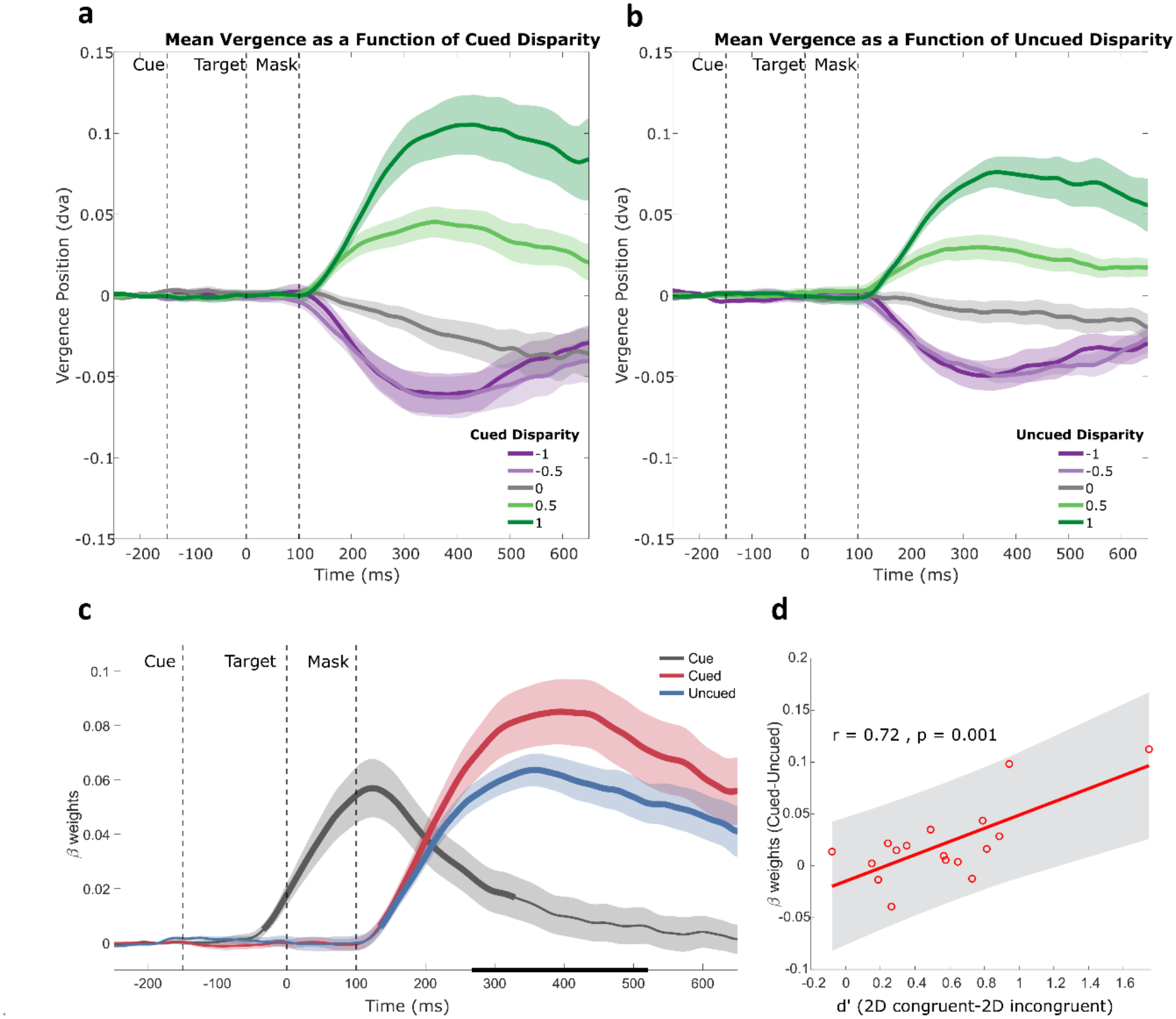
Vergence responses across stimulus conditions and perceptual correlations. (a) Mean vergence position as a function of time. Separate lines indicate disparity of the cued stimulus. Shaded areas represent within-participant standard error corrected according to the Cousineau-Morey method. (b) Same as (a) for the uncued stimulus. (c) Mean regression weights for cue disparity, cued stimulus disparity, and uncued stimulus disparity, as a function of time. Shaded areas indicate standard error of the mean. Thicker segments along the regression curves show temporal clusters where regression coefficients differ significantly from zero. The thicker segment along the horizontal axis shows the temporal cluster where cued and uncued stimulus-related coefficients were significantly different from each other. (d) Correlation between the difference of regression weights for cued and uncued stimuli, and the differences in sensitivity (d′) between the 2D-congruent and 2D-incongruent stimuli. Dots represent data from individual participants. The line depicts the linear regression fit and shaded area indicates 95% confidence interval.

Therefore, the disparity of both the cued and uncued stimuli drove vergence eye movement responses of the participants. To quantify the relative contributions of cue, cued-stimulus, and uncued-stimulus disparity to vergence responses, we fitted a multiple linear regression model to the vergence traces at each time point. The model included cue disparity, cued-stimulus disparity, uncued-stimulus disparity, together with interactions between cue disparity and each stimulus disparity. Vergence latency was defined as the first time point at which the corresponding regression coefficient exceeded a fixed threshold (β > 0.01). The cue-disparity effect emerged 134 ms after cue onset (median latency, 95% bootstrap CI [119, 151]). Cued and uncued stimulus related responses showed similar latencies relative to target onset (median latencies, 146 ms 95% bootstrap CI [131, 161] and 147 ms 95% bootstrap CI [134, 162], respectively).

Figure 3c shows the resulting regression coefficients (interactions are omitted for better readability) averaged across participants. To investigate the temporal dynamics, we performed cluster-based permutation tests on the time-resolved regression coefficients. Significant time intervals are indicated by thicker segments of the corresponding regression curves. The cue-disparity effect was significant from 117-480 ms (*p* = 0.004) relative to cue onset, whereas the cued and uncued stimulus disparity effects were significant from 135-651 ms (both *ps* < 0.001) and 136–651 ms relative to target onset, respectively. Neither interaction term showed a significant temporal cluster. The cued–uncued difference was significant from 268 to 522 ms after stimulus onset.

The cued condition showed significantly higher regression weights than the uncued condition (mean difference = 0.021, 95% bootstrap CI [0.011, 0.032]). To investigate how vergence responses relate to task performance, we correlated the difference in regression weights between cued and uncued stimuli with the differences in motion discrimination sensitivity (d′) between the 2D-congruent and 2D-incongruent stimuli across participants. Figure 3d shows the positive correlation between vergence and sensitivity differences (r = 0.72, *p* = 0.001), such that participants showing larger vergence differences between cued and uncued conditions also exhibited stronger perceptual cueing effects. In a similar analysis on median response times, vergence differences were not correlated with response time differences (r = -0.16, *p* = 0.54).

## Discussion

### No effect of attention in depth

We investigated the orienting of attention in depth. To do so, we varied the relative 2D spatial location between exogenous attentional cues and target stimuli (either 2D-congruent or 2D-incongruent). We also varied the relative depth (disparity) between the cue and the target. We found a clear and expected effect of the 2D spatial location of the cue relative to the target, with far better performance (approximately 0.5 units of d’, see Fig. 1a-c) and shorter response times (approximately 20 ms, see Fig. 1d-f) when the cue was displayed at the same 2D location as the target, as compared to when it was displayed on the opposite side. These results are in agreement with a wealth of studies over the past 50 years^1,15–18^ and demonstrate a clear exogenous orienting of attention. Note that in this experiment, the position of the cue was uninformative about the position of the target, and therefore the appearance of the cue oriented attention despite its lack of informativeness^16,17^.

However, although the cue clearly oriented attention to its 2D location, we found no evidence for an orienting of attention in depth. Performance and response times were unmodulated by the relative depth between the cue and the target (see Fig. 1c,f). This was true when the cue was both 2D-congruent and 2D-incongruent. Of course, we cannot completely exclude a potential role of attention in depth, provided different disparity values or larger number of trials. But this effect, if it exists, would be dramatically smaller than the large and robust attentional modulations elicited by the 2D position of the cue.

Even though the disparity of the cue failed to attract attention to a given depth, it could still have modulated the participants’ perception, for instance by more strongly or quickly orienting attention for cues with crossed disparities than uncrossed disparities^19,20^. Here we found no evidence for this hypothesis. The task performance of the participants was unmodulated by the disparity of the cue, regardless of the congruency between the cue and target disparity. In other words, in this experiment the orienting of attention appeared to be a virtually “depth-blind” process. In fact, the disparity of the target failed to modulate motion discrimination performance. This points to a possible dissociation between perception and oculomotor behavior (e.g. ^21–24^), with ocular following facilitated by motion at or near the horopter^25,26^, while motion perception is not (see also^27^).

There are various possible explanations why we did not observe an orienting of attention in depth. Firstly, participants might not have perceived depth with our stimuli. However, as we show below, the participants’ vergence responses were modulated by the disparity of both the cues and the targets, so we can reasonably assume that they elicited depth perception (as the participants also reported subjectively). Secondly, attention in depth might have a different time course than attention oriented towards 2D locations. This is unlikely because in previous work we have shown that disparity is processed as quickly as other visual features^28,29^ and that attention in depth, when measurable, has an identical time course as for 2D locations^13^. Thirdly, the depth of the cue was uninformative about the depth of the target. But this was also true about the 2D location of the cue, which elicited clear attentional capture. Therefore, it seems unlikely that the participants were able to selectively ignore the depth of the cue while remaining unable to ignore its 2D location. Finally, a previous study suggested that attention is oriented in depth only when the task is relatively difficult^30^. Here, however, motion coherence was individually titrated with an adaptive staircase, so the discrimination was demanding by design. If task difficulty were the critical factor, our design if anything should have favored depth-selective orienting, which makes the absence of any disparity modulation even more striking.

### Vergence responses modulated by attention

We then investigated the changes in vergence angle elicited by the abrupt appearance of the cue and stimuli. Such vergence responses are known to be fast, reflexive and highly stereotypical^31–35^. We found clear vergence responses to the disparity of both cue and stimuli (see Fig. 3a,b). This observation is important because one could have argued that the cues failed to attract attention in depth because the signals they provided were too weak, for example because they were too briefly displayed. We can conclude from these vergence responses that the required stereoscopic signals, for both the cue and the stimuli, have been adequately processed by the participants.

We further found that these vergence responses correspond to a combination of the disparity of the two stimuli (target and distractor), consistent with the spatial pooling of disparity signals described for short-latency vergence^31,36^. However, we found that the disparity of the cued stimulus contributed more to the vergence response regardless of whether the cued location contained the target or not. This result contrasts our previous observations: while the disparity of the cue seemingly failed to attract attention to a specific depth plane, the disparity signal at the cued location was nonetheless sharpened as compared to the disparity signal at the uncued location, in a similar way that it strengthened the perceived motion signals (revealed by a higher sensitivity at the cued location). A demonstration of this equivalency is given by the significant correlation between the attentional effect on discrimination performance and eye movements (see Fig. 3d).

Our results provide important information about where attention acts along the hierarchy of visual processing. Other visuomotor processes are known to be influenced by exogenous attention, including microsaccades^37^, OKN^38^, smooth pursuit^39^ or pupillary responses^40^. However, the disparity signals driving vergence differ in important ways from those supporting depth perception: vergence responds to absolute rather than relative disparity^41^, and to anticorrelated stereograms that elicit no depth perception^42^. While the precise physiological underpinning of vergence control in the cortex remains unclear, there is some evidence that it might originate, at least in macaques, in the medial superior temporal area (area MST) of the dorsal visual pathway^36,43,44^. Consequently, attention acts, at least in part, on disparity signals that are not exclusively underlying depth perception. In good agreement with this hypothesis, recent physiological investigations found that TMS stimulations in the occipital cortex, but not the frontal cortex, disrupt the exogenous orienting of attention^45^, in contrast with endogenous attention, which seems to originate in frontal areas^46–48^. This result also argues against a complete coupling of the orienting of attention and eye-movements^49–51^.

Taken together, our perceptual and oculomotor results describe a dissociation. Attention was allocated to a two-dimensional location and, once there, modulated whichever signals were present at that location, including disparity signals that the participants never used to guide their perceptual decisions. Depth information was thus processed, weighted by attention, and fed to the oculomotor system, without depth itself serving as a dimension along which attention was oriented. This pattern is hard to reconcile with a genuinely volumetric attentional spotlight, and it is equally hard to reconcile with a system in which depth is simply discarded.

## Conclusion

In conclusion, our results suggest that attention does not operate in a proper, unified, 3-dimensional space but rather on a 2-dimensional representation supplemented by some depth information^52^. Depth is probably just another attentional feature^53,54^, carried by the selected location rather than defining it. The oculomotor consequences we report here indicate that this feature is nevertheless weighted by attention, and that vergence eye movements offer a sensitive, continuous read-out of attentional allocation that does not depend on the participant’s perceptual report.

## Methods

### Participants

Eighteen participants (aged 21-37) participated in the experiment. They had normal or corrected-to-normal vision and stereoacuity of 70 arcsec or better as measured with the Randot stereoacuity test (Precision Vision, La Salle, IL). All participants, except for the authors BC and DE, were naive to the experimental hypothesis. Experiments were conducted in accordance with local and international regulations (Declaration of Helsinki). The protocol was approved by the institutional research ethics board of the Fachbereich Psychologie of the Philipps Universität Marburg (Aktenzeichen 2023-12k), and participants provided informed consent.

### Apparatus

Stimuli were generated in MATLAB (MathWorks, Natick, MA, USA) using the Psychophysics Toolbox^55^ and presented on a VIEWPixx monitor (VPixx, Saint-Bruno, Canada) subtending 48 × 27 dva at a viewing distance of 57 cm. Eye movements were monitored binocularly at 1000 Hz using an Eyelink 1000 (SR-research, Ottawa, Canada). The eye-tracker was calibrated using a 9-dots calibration procedure at the beginning of each experiment. Stereoscopic vision was achieved through sequential stereo at 120Hz using Volfoni Edge shutter glasses (Volfoni, Paris, France).

### Stimulus

Two random dot kinematograms (RDKs) were presented at 7 dva right and left of the fixation point at the center of the screen. RDKs consisted of black and white dots (radius = 3 arcmin) randomly moving within a circular aperture of 3.5 dva radius (10 dots.dva^-2^). Each dot moved at a constant speed of 5 dva.s^-1^ with unlimited lifetime. Dots that exited the aperture were replotted on the opposite side of the aperture.

Within one of the RDKs (target), a fraction of dots moved coherently either upward or downward. Before stimulus presentation, a cue consisting of four small white squares (0.7 dva) was presented either at the same side of the fixation point as the upcoming target (2D congruent) or at the opposite side where the distractor would be presented (2D incongruent). The distractor RDK consisted of only randomly moving dots (no coherent motion). A mask consisting of two RDKs was presented at both stimulus locations following stimulus offset.

Binocular disparity was independently manipulated for the cue, target, and distractor, with five possible disparity levels: −1, −0.5, 0, 0.5, or 1 dva, resulting in five possible planes of different perceived depth relative to the fixation plane.

### Experimental Procedure

Data were collected across two sessions conducted on separate days. Participants performed a 2AFC motion discrimination task while their eye movements were recorded. In the first session, the motion coherence threshold was measured using an adaptive double staircase procedure converging to 80% correct trials, with 60 trials per staircase. The threshold measurement was identical to the main experiment, except that stimuli were always at 0-disparity, and the cue was always congruent. Motion coherence threshold was calculated as the average of the last seven trials of each staircase.

In the main experiment, target stimulus was set to each participant’s motion coherence threshold. Cue validity was set to 50%, in other words, the cue was uninformative. Five disparity levels were used (−1, −0.5, 0, 0.5, and 1 dva). For each target disparity level, there were 10 experimental conditions defined by the combination of cue congruency (2D congruent or 2D incongruent) and cue disparity level. Each condition comprised 32 trials, resulting in a total of 1600 trials.

Each trial began with a pseudorandomized fixation period (fixed 500 ms + exponentially distributed random duration of mean 500 ms: *λe*^−*λt*^, with 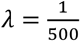). The cue was then presented for 50 ms, with a cue-target onset asynchrony (CTOA) of 150 ms. The stimulus was presented for 100 ms and was immediately followed by a 100 ms mask consisting of two RDKs. The mask RDKs matched the disparities of the corresponding stimulus RDKs, such that the mask at the target location matched the target disparity and the mask at the distractor location matched the distractor disparity. Participants had unlimited response time to report the coherent motion direction and received auditory feedback. The next trial began following an intertrial interval of 200 ms.

### Analysis

Data from one participant who exhibited an opposite cueing effect (i.e., lower performance in 2D congruent compared to 2D incongruent conditions) were excluded from all analyses. In addition, one participant had missing eye-tracking data for one session; data available from this participant were included in the analyses. Trials in which participants did not maintain fixation (the eye position was further away from the fixation point than 2 dva) were excluded from analysis (11 % of all trials).

Motion discrimination sensitivity was estimated per condition and participant by transforming the proportion of correct answers (P_C_) to z-scores and calculating d′ using the formula:

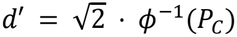

where *φ*^−1^ the inverse of the standard normal cumulative distribution function. To prevent infinite d′ estimates, extreme proportions were corrected by replacing values of 1 with (n−0.5)/n, and values of 0 with 0.5/n, where n is the number of trials for the corresponding condition^56^. Trials with extreme response time values (below 100 ms or above 1000 ms) were excluded from response time analyses. Statistical analyses were performed in MATLAB using the *fitlme* function. We used linear mixed-effects (LME) models with 2D congruency, target disparity, and cue disparity as fixed effects and participant as a random intercept (Wilkinson notation: Response ∼ 2D congruency * Target disparity * Cue disparity + (1 | Participant)). Significance was assessed using ANOVA on the fitted mixed-effects models.

Disparity difference was defined as the difference between target and cue disparity (target−cue) and calculated with disparity values corrected for fixation disparity. To this end, displayed binocular disparity values were corrected for each trial by subtracting the vergence angle measured at stimulus onset. Corrected disparities were computed separately for cue and target. Resulting disparity difference values were discretized into 0.5 dva intervals spanning −2 to 2 dva. Motion discrimination sensitivity and response time measures were computed using binned disparity difference values. LME models with 2D congruency and disparity difference as fixed effects and participant as a random intercept were fitted to data (Wilkinson notation: Response ∼ 2D congruency * Disparity difference + (1 | Participant)). Observation weights were included to account for unequal numbers of trials across bins.

For visualization in Figure 2, within-participant standard errors were computed using Cousineau-Morey method to remove between-participant variability. Data for each participant were normalized by subtracting the participant mean across conditions and adding the grand mean across participants^57^. Standard errors were then adjusted using the Morey correction factor to account for the underestimation introduced by the normalization procedure^58^.

Vergence was computed as the difference in visual angle between right and left eye position relative to fixation. Trials with fixation violations and/or inconsistent binocular eye tracking (e.g. one eye is obscured by the frame of shutter glasses) were excluded from the analysis (29% of all trials). For each trial, raw traces of vergence angle were baseline-corrected by subtracting the mean vergence angle in the 100 ms window before cue onset and smoothed with a Gaussian kernel (σ=10 ms). For visualization in Figure 3a, raw vergence traces were additionally normalized on a trial-by-trial basis by subtracting the mean vergence position computed across all trials.

To quantify the contribution of disparity signals to vergence responses, a linear regression model was fitted at each time point of the vergence time course. The model included cue disparity, cued stimulus disparity, and uncued stimulus disparity, together with cue×cued stimulus and cue×uncued stimulus interaction terms as predictors. Regression coefficients were estimated separately for each participant and time point, yielding time-resolved β weight time courses for each predictor.

To identify time periods during which the regression coefficients differed significantly from zero, cluster-based permutation tests were performed separately for each coefficient across participants. At each time point, one-sample t-statistics were computed and clusters were formed using a two-sided threshold of α = 0.05. For each coefficient, a null distribution was generated using 100,000 sign-flipping permutations across participants. Clusters were considered significant at *p* < 0.05.

To estimate response latencies, vergence onset was defined as the first time point at which the corresponding regression coefficient exceeded a fixed threshold (β>0.01). Statistical inference was performed using a non-parametric bootstrap procedure with replacement (100,000 iterations). For each iteration, β time courses were averaged across the resampled participants and the first threshold crossing was identified. The resulting bootstrap distributions were used to estimate the median latency and 95% confidence intervals, defined by the 2.5th and 97.5th percentiles of the distributions.

To compare cued and uncued conditions, regression coefficients were averaged for each bootstrap iteration across time points within the significant cued–uncued cluster identified by the cluster-based permutation test. Condition differences were computed within each iteration by subtracting the time window-averaged uncued regression weights from cued regression weights, generating a bootstrap distribution of cued–uncued differences. Two-sided 95% confidence intervals were obtained from the 2.5th and 97.5th percentiles of the bootstrap distribution, and effects were considered significant when confidence intervals did not include zero. We then calculated Pearson correlation coefficients between these cued–uncued differences in regression coefficients and the 2D congruent–incongruent differences in sensitivity (d′) and response time to relate vergence responses to task performance.

## Data availability

Data are available at https://doi.org/10.5281/zenodo.24947448.

## Acknowledgements

Funded by the Deutsche Forschungsgemeinschaft (DFG, German Research Foundation) – 524696675 to D.E. and B.C.; the CRC/TRR-135 (Project No. 222641018), European Union: PLACES, and the Deutsche Forschungsgemeinschaft under Germany’s Excellence Strategy (EXC 3066/1 “The Adaptive Mind”, Project No. 533717223) to F.B. Open access funding provided by the Open Access Publishing Fund of Philipps Universität Marburg. Open Access funding enabled and organized by Projekt DEAL.

## Contributions

All authors designed the experiment. D.E. collected the data. D.E. and B.C. analyzed the data. All authors reviewed the manuscript.

## Corresponding author

Correspondence to

---

**Fig. S1.**
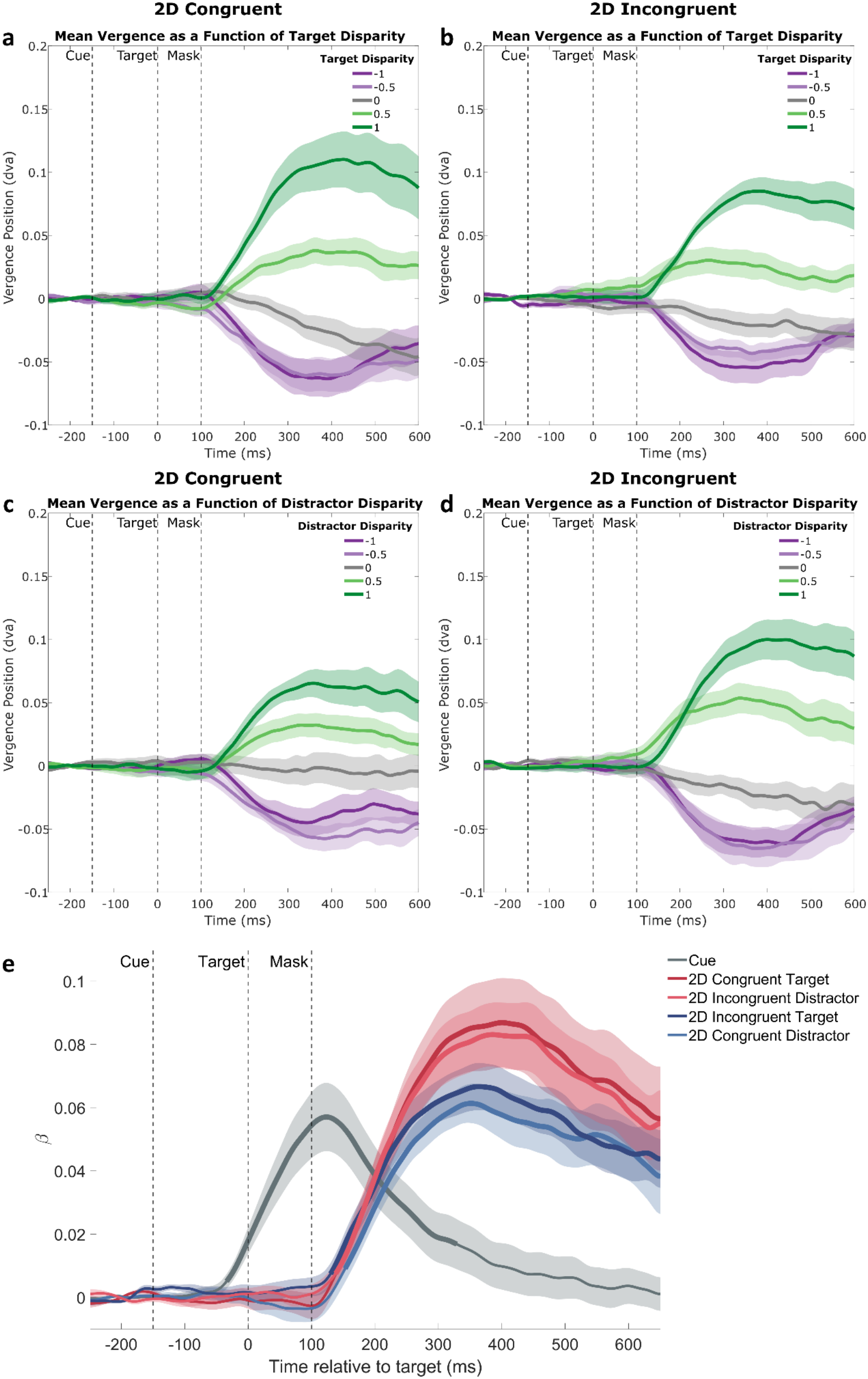
Vergence responses across congruency and stimulus conditions. (a) Mean vergence angle as a function of time. Separate lines indicate disparity of the target stimulus in 2D congruent trials. (b) Same as (a) for 2D incongruent trials. (c) Mean vergence position as a function of time. Separate lines indicate disparity of the distractor stimulus in 2D congruent trials. (d) Same as (c) for 2D incongruent trials. (e) Mean regression weights for cue disparity, target disparity in 2D congruent trials, target disparity in 2D incongruent trials, distractor disparity in 2D congruent trials and distractor disparity in 2D incongruent trials as a function of time. Shaded areas indicate standard error of the mean. Thicker segments along the regression curves show temporal clusters corresponding regression coefficients differ significantly from zero.

